# From *in silico* drug prediction to *in vitro* evaluation: Vorinostat modulates disease-associated phenotypes in Cockayne syndrome patient-derived brain organoids

**DOI:** 10.64898/2026.12.08.772280

**Authors:** Alessia Lofrano, Wasco Wruck, James Adjaye

## Abstract

**Background:** Cockayne syndrome is a rare autosomal recessive disorder characterized by impaired neurodevelopment and progressive neurological decline. Patient-derived neuronal models exhibit altered expression of genes involved in neuronal development and cholesterol metabolism. This study investigated whether *in silico* prediction of disease-associated transcriptional signature reversal could identify a compound capable of modifying these phenotypes *in vitro*.

**Methods.:** Neural progenitor cells and brain organoids were generated from CS789, a human induced pluripotent stem cell line carrying a homozygous pathogenic *ERCC6* variant, and the healthy control UM51. SigCom LINCS was used to screen for compounds predicted to reverse CS789-associated transcriptional signatures in two organoid RNA-sequencing datasets, each comparing CS789 with a different unaffected control line. Vorinostat was tested in neural progenitor cells (1 µM for 24 h) and day-60 brain organoids (10 µM for 24 h). Readouts included transcriptomic responses, filipin III fluorescence as a measure of unesterified cholesterol, and neuronal and lysosome-associated markers.

**Results.:** Compared with control UM51, CS789 cultures exhibited delayed neural rosette outgrowth. Vorinostat was identified as a predicted signature reverser in both datasets. In treated CS789 organoids, the expression of selected genes associated with cholesterol handling and neurodegeneration shifted towards the UM51 profile, and filipin III fluorescence decreased. Additionally, the expression level of the progenitor marker SOX2 decreased, whereas the neuronal marker MAP2 showed increased expression. In CS789 neural progenitor cells, vorinostat partially improved the organisation of nestin-positive intermediate filaments.

**Conclusions:** Vorinostat partially reversed a subset of the CS789-associated transcriptional signature and reduced unesterified cholesterol-associated fluorescence in patient-derived brain organoids. These findings support combining transcriptomics drug prioritization with phenotypic testing in human neuronal models and identify sterol handling and neuronal differentiation as candidate processes for follow-up studies with additional healthy control and Cockayne syndrome iPSC lines.

## Background

Cockayne syndrome (CS) is a rare autosomal recessive disorder characterized by growth failure, neurological abnormalities, and progressive multisystem involvement^1–3^. Its estimated incidence is approximately 1 in 250,000 live births, with a prevalence of 2.5 cases per million individuals ^1,4^. Approximately 70% of affected individuals carry biallelic pathogenic variants in *ERCC6*, located on chromosome 10q11 and encoding the Cockayne syndrome group B protein (CSB), whereas approximately 30% harbor pathogenic variants in *ERCC8*, located on chromosome 5q12 and encoding the Cockayne syndrome group A protein (CSA) ^5,6^. Based on age at onset and clinical severity, CS is traditionally classified into three subtypes. Type I (classic CS) typically manifests during early childhood; type II is characterized by severe manifestations present at birth or during early infancy; and type III represents a milder phenotype with later onset and a more slowly progressive clinical course. Cerebro-oculo-facio-skeletal (COFS) syndrome is considered part of the severe prenatal end of the CS phenotypic spectrum and shares several clinical features with type II CS^1,5^.

Neurological impairment is a major determinant of disease severity and clinical outcome in CS. Individuals with CS frequently exhibit microcephaly, abnormal brain development, impaired myelination, and progressive white matter abnormalities^1–3^. These manifestations may reflect the interaction between early neurodevelopmental disturbances and subsequent neurological deterioration. Severe white matter abnormalities, including profound hypomyelination or an absence of myelination, have been described in patients with COFS syndrome, while leukodystrophy and progressive cerebral white matter degeneration have also been reported across the CS spectrum^4^. Such abnormalities are consistent with defects in the formation and maintenance of myelin sheaths, which are essential for axonal insulation and efficient neuronal signal transmission. Despite the recognition of these neurological manifestations, the cellular and molecular mechanisms underlying their development and progression remain incompletely understood. In particular, the contribution of disease-associated molecular alterations to early human neuronal development warrants further investigation.

CS is characterized by defects in DNA damage responses, particularly defective transcription-coupled nucleotide excision repair (TC-NER)^7^. In individuals with *ERCC6*-associated CS, loss of functional CSB compromises the cellular response to DNA lesions that block RNA polymerase II, thereby impairing transcription-coupled lesion repair and the subsequent recovery of transcription^8–11^. Although defective TC-NER accounts for important disease manifestations, including UV sensitivity, it does not fully explain the broad neurological phenotype, suggesting that additional cellular functions of CSB contribute to disease pathogenesis^12,13^. Indeed, accumulating evidence indicates that CSB participates in the regulation of transcriptional programmes involved in neuronal development and function. Studies in human neuronal cells have demonstrated its involvement in neuronal differentiation and neurite formation^14^. Furthermore, patient-derived neuronal cultures have revealed reduced synaptic density and altered neuronal network synchrony, thus indicating that CSB deficiency may affect neuronal maturation and connectivity beyond its canonical role in DNA repair^15^. In addition to its nuclear functions, CSB has also been implicated in the maintenance of mitochondrial homeostasis and mitophagy, further broadening the range of cellular processes potentially involved in CS pathogenesis^16^. Recently, Szepanowski et al. reported alterations in neurodevelopmental and synaptic gene expression, together with enrichment of transcripts associated with cholesterol biosynthesis, in patient-derived neurospheres and cerebral organoids^17^.

These findings raise the possibility that altered cholesterol metabolism represents an additional component of CS-associated neuropathology. However, whether these transcriptional changes are accompanied by measurable alterations in cholesterol homeostasis, particularly the accumulation of unesterified cholesterol in human neuronal tissue, remains to be established^18–20^. Cholesterol is an essential component of neuronal membranes and plays important roles in membrane organization, neurite development, synapse formation and myelination. Its synthesis and distribution are particularly important during brain development, when rapid cellular growth and differentiation require tightly regulated sterol availability^21,22^. Consequently, disturbances in cholesterol biosynthesis or intracellular trafficking may affect several processes required for normal neuronal development.

Altered cholesterol trafficking and homeostasis have also been implicated in other neurological disorders, including Niemann–Pick disease type C and Parkinson’s disease^23–25^, thus further supporting the relevance and importance of investigating cholesterol-related mechanisms in human neuronal models.

Mouse models of CS have provided important insights into the molecular consequences of CSB deficiency, including impaired DNA repair and mitochondrial homeostasis^18,19^. Nevertheless, these models do not fully recapitulate the complexity of the human neurological phenotype, thus highlighting the need for complementary human-based experimental systems^12,20,26,27^.

Human induced pluripotent stem cells (hiPSCs) derived from patients offer a complementary approach to investigate disease-associated mechanisms while retaining the genetic background of the affected individual. Their differentiation into neural progenitor cells (NPCs) enables the investigation of early neuronal developmental phenotypes, whereas 3D brain organoids provide a more complex cellular environment in which to examine molecular and structural alterations associated with human neurodevelopment. Importantly, patient-derived brain organoids also offer a platform for evaluating candidate therapeutic compounds and determining whether molecular alterations can be modulated in a human neuronal context^28,29^. These models are particularly valuable for studying disorders affecting early human brain development, as they provide access to developmental processes that are difficult to investigate directly in patients. Nevertheless, organoid generation, differentiation, and characterization are time-consuming and resource-intensive, thus limiting the feasibility of directly screening large numbers of compounds^30,31^. Integrating computational drug prioritization with patient-derived stem cell models may provide a more efficient strategy enabling the identification of promising candidates for subsequent experimental evaluation and validation.

Transcriptomic signature reversal represents one such computational approach. By comparing disease-associated gene expression profiles with reference transcriptional responses to pharmacological perturbations, this strategy identifies compounds predicted to counteract disease-associated transcriptional changes. SigCom LINCS provides a platform for this analysis by enabling the identification and prioritization of compounds whose transcriptional signatures oppose a given disease-associated expression profile^32^. Although predicted signature reversal does not necessarily translate into functional improvement, it provides a rational framework for selecting candidate compounds for experimental investigation. Subsequent evaluation in patient-derived neuronal models can determine whether predicted transcriptional effects are accompanied by changes in disease-associated cellular and biochemical phenotypes, thereby connecting computational predictions with experimental evidence.

Vorinostat, a pan-histone deacetylase inhibitor, was approved by the US FDA in 2006 for cutaneous manifestations of cutaneous T-cell lymphoma^33–35^. The subsequent approval of Givinostat for Duchenne muscular dystrophy extended the clinical use of HDAC inhibitors to an inherited disorder^36^. In preclinical studies, vorinostat improved contextual memory in a mouse model of Alzheimer’s disease and reduced cholesterol accumulation in fibroblasts from patients with Niemann–Pick disease type C1^37,38^. In a patient-derived iPSC model of alpha-1 antitrypsin deficiency, SAHA reduced intracellular Z-alpha-1 antitrypsin polymer burden and increased the expression of several heat-shock protein genes in hepatocyte-like cells^39^. Together, these findings support investigating whether vorinostat can modulate disease-associated phenotypes in patient-derived neuronal models of Cockayne syndrome (CS).

In this study, we tested whether a computationally predicted signature reverser could oppose CS789-associated gene expression changes and modify measurable neuronal phenotypes. SigCom LINCS was used to identify compounds predicted to reverse disease-associated transcriptional signatures. To assess the consistency of these predictions across different comparator groups, we analysed two organoid RNA-sequencing datasets derived from the same CS789 hiPSC line: one generated in the present study and the other obtained from the published study by Szepanowski et al^17^. Vorinostat emerged as a predicted signature reverser in both analyses and was therefore selected for experimental evaluation. We then tested vorinostat in patient-derived neural progenitors and organoids and evaluated its effects on global gene expression, unesterified cholesterol and specifically the expression of neuronal markers.

## Materials and mathods

### Cell culture and experimental treatment

Two human induced pluripotent stem cell (hiPSC) lines were used in this study: the healthy male-derived UM51 line and CS789, a patient-derived line associated with cerebro-oculo-facio-skeletal (COFS) syndrome. CS789 was derived from dermal fibroblasts derived from an 11-month-old male diagnosed with COFS and carrying a homozygous p.R683X mutation in exon 10 of *ERCC6*.

All hiPSC lines were maintained on Matrigel-coated culture plates (Corning) in StemMACS™ iPS-Brew XF medium (Miltenyi Biotec). Cells were propagated either as colonies or following dissociation into single-cell suspensions, according to experimental requirements. For colony-based passaging, cells were detached using calcium- and magnesium-free Dulbecco’s phosphate-buffered saline (DPBS; Gibco, Thermo Fisher Scientific), collected by centrifugation at 40 × g for 3 min, and resuspended in fresh StemMACS™ iPS-Brew XF medium. For single-cell passaging, cultures were treated with pre-warmed Accutase (Life Technologies) for 3 min at 37 °C, followed by centrifugation at 190 × g for 3 min. Cells were subsequently resuspended in StemMACS™ iPS-Brew XF medium supplemented with 10 µM Y-27632 (Sigma-Aldrich). Culture medium was replaced daily.

### Genomic DNA Isolation, PCR Amplification, Molecular Cloning, and Sequence Analysis

Genomic DNA (gDNA) was extracted from UM51and CS789 cell lines using the innuPREP DNA Mini Kit 2.0 (Analytik Jena, Germany) according to the manufacturer’s protocol. The concentration and purity of the isolated gDNA were determined spectrophotometrically using a NanoDrop.

Target regions within the *ERCC6* (CSB) gene were amplified by polymerase chain reaction (PCR) using exon-specific primer pairs listed in Supplementary Table S2. PCR reactions were performed under the following thermal cycling conditions: an initial denaturation at 94 °C for 15 s, followed by 40 amplification cycles consisting of denaturation at 94 °C for 5 s, annealing at 60 °C for 5 s, and extension at 72 °C for 30 s, with a final extension step at 72 °C for 2 min.

PCR amplicons were purified using QIAquick PCR Purification Kit (QIAGEN, Hilden, Germany) according to the manufacturer’s instructions and subjected to Sanger sequencing. Sequencing was performed by the Genomics & Transcriptomics Laboratory (GTL), Biological and Medical Research Center (BMFZ), Heinrich Heine University Düsseldorf.

Sequence chromatograms were analyzed, and the CS789 sequence was aligned with the genomic sequence of *ERCC6* (UM51) using Benchling.

### Filipin III Staining of Stem Cell-Derived Organoid Cryosections

Filipin III staining was performed on cryosections of stem cell-derived organoids to assess cellular free cholesterol. Cryosections were air-dried at room temperature (RT) for 20 min, after which a hydrophobic barrier was drawn around each organoid section using a PAP pen. Sections were gently washed three times with PBS for 5 min per wash to remove residual OCT embedding medium. Samples were then fixed with 4% paraformaldehyde (PFA) for 15 min at RT, followed by three washes with PBS for 5 min each.

For Filipin III staining, Filipin III (Sigma-Aldrich/Merck, cat. no. SAE0087, 1 mL) was freshly diluted 1:10 in PBS immediately before use. A volume of 100 µL of the working solution was applied to each organoid cryosection and incubated for 1 h at RT under light-protected conditions to minimize photodegradation and photobleaching. Following incubation, sections were washed three times with PBS for 5 min each.

For nuclear counterstaining, propidium iodide (PI; BD Pharmingen, cat. no. 51-66211E) was diluted in PBS to a final concentration of 0.35 µg/mL. Sections were incubated with PI for 1 h at RT in the dark. Following PI incubation, sections were washed with PBS and imaged immediately.

Fluorescence images were acquired using a fluorescence microscope

Filipin III fluorescence intensity was quantified using ImageJ/Fiji. Regions of interest (ROIs) corresponding to the organoid tissue were defined consistently across samples, and fluorescence intensity was measured using identical analysis parameters for all experimental groups. Filipin III fluorescence intensity was normalized to the corresponding PI fluorescence intensity for each analyzed sample. The normalized Filipin III/PI fluorescence ratio was used for subsequent statistical analysis and comparison between experimental conditions. Each experimental condition was analyzed using three independent replicates (n = 3). Quantitative fluorescence intensity data obtained from ImageJ/Fiji were compiled and statistically analyzed using GraphPad Prism. Differences between experimental conditions were evaluated using one-way analysis of variance (one-way ANOVA). Data were graphically represented using GraphPad Prism. Statistical significance was defined as p < 0.05.

### Western blotting

For immunoblot analysis, 35 µg of total protein per sample was resolved by SDS–PAGE on 4–12% gradient gels (Invitrogen, Carlsbad, CA, USA). Following electrophoresis, proteins were transferred to 0.45-µm nitrocellulose membranes (Cytiva) under cooled conditions at 300 mA for 3 h. Membranes were subsequently blocked for 1 h at RT in 5% milk prepared in Tris-buffered saline containing 0.1% Tween-20 (TBS-T; Carl Roth). Membranes were incubated with the respective primary antibodies overnight at 4 °C (1:1000 dilution), followed by three washes with TBS-T for 5 min each. Appropriate secondary antibodies were then applied at a dilution of 1:2500 for 1 h at RT. Details of all antibodies are provided in Supplementary Table 1. GAPDH was used as loading control for normalization. Protein signals were developed using ECL Western Blotting Detection Reagents (ThermoFisher Scientific) and acquired with a Fusion X imaging system (Peqlab). Densitometric analysis was performed using FusionCapt Advance software FX7 16.08 (Peqlab).

### Reverse transcription quantitative PCR

Total RNA was isolated from day 60 brain organoids using the innuPREP RNA Mini Kit 2.0 (Analytik Jena GmbH) according to the manufacturer’s protocol for adherent cells. RNA concentration and quality were assessed prior to reverse transcription. For cDNA synthesis, 500 ng of total RNA was reverse transcribed using the TaqMan Reverse Transcription Kit (Applied Biosystems). Quantitative PCR was performed using 50 ng/µL cDNA, Power SYBR™ Green Master Mix (Life Technologies), and gene-specific primers listed in Supplementary Table 2. Amplification and fluorescence detection were carried out using a ViiA™ 7 Real-Time PCR System (Life Technologies). Each sample was analyzed in technical triplicates, with three independent biological experiments performed. Relative transcript abundance was normalized to *RPLP0* expression, and changes in gene expression were determined relative to the corresponding DMSO-treated control using the comparative ΔΔCt method. Statistical analyses were conducted using two-way analysis of variance (ANOVA) or unpaired t-test in GraphPad Prism v8.0.2 (GraphPad Software), with *P* < 0.05 considered statistically significant.

### Neurosphere volume estimation

Neurosphere volumes were estimated from bright-field images acquired on days 13 and 14 using ImageJ. A mask was generated for each image, and individual neurospheres were selected using the oval selection tool. Each neurosphere was approximated as a sphere, and its area was measured. On day 13, 56 UM51 and 35 CS789 neurospheres were analyzed. On day 14, 42 neurospheres were analyzed per cell line.

### Immunostaining of hiPSCs, NPCs and cerebral organoids

For immunocytochemical analysis, hiPSCs or neural progenitor cells (NPCs) were fixed with 4% paraformaldehyde (PFA; Polysciences) for 10 min at RT. Cells were then washed three times with PBS and permeabilized with 0.1% Triton X-100 (Sigma-Aldrich) in PBS for 30 min at RT. Following three additional PBS washes, non-specific antibody binding was blocked by incubation with 3% bovine serum albumin (BSA; Carl Roth) in PBS for 1h at RT.

For immunofluorescence analysis of cerebral organoids, organoids were fixed in ice-cold 4% PFA for 1 h at RT and washed three times with PBS. Organoids were subsequently cryoprotected for 24 h at 4 °C in 30% sucrose containing Trypan Blue prepared in PBS. Following it, organoids were embedded in Tissue-Tek OCT Compound 4583 (Sakura Finetek, Umkirch, Germany) using cryomolds, snap-frozen in liquid nitrogen, and stored at −80 °C until sectioning. Organoids were sectioned at 10 µm using a CM1850 cryostat (Leica, Nussloch, Germany), and sections were collected onto Superfrost Plus slides (Thermo Fisher Scientific, Waltham, MA, USA). Sections were permeabilized with 0.5% Triton X-100 in PBS for 10 min at RT and blocked for 1 h at RT using 3% BSA.

Following sample preparation, hiPSC/NPC cultures and organoid sections were incubated overnight at 4 °C with the appropriate primary antibodies diluted 1:400 in 3% BSA. Samples were then washed for 5 min with PBS containing 0.05% Tween-20, followed by two washes with PBS. Fluorescently labelled secondary antibodies were diluted 1:400 in 3% BSA and incubated with the samples for 1 h at RT in the dark. Hoechst 33258 (1:10,000; Thermo Fisher Scientific) was included during secondary antibody incubation for nuclear counterstaining. Samples were subsequently washed with PBS and prepared for imaging.

Fluorescence images were acquired using a Zeiss LSM 700 fluorescence microscope (Carl Zeiss). Individual fluorescence channels were processed and merged using ImageJ (National Institutes of Health, Bethesda, MD, USA). Details of the primary and secondary antibodies used are provided in Supplementary Table 2.

### Next-generation bulk RNA sequencing

Following RNA extraction, 600 ng of total RNA from each sample was submitted to GENEWIZ (Azenta Life Sciences) for total RNA sequencing. RNA quality and quantity were assessed prior to library preparation. Following library preparation and quality control, sequencing was performed on an Illumina NextSeq2000 platform. Library preparation and sequencing were conducted by GENEWIZ according to the manufacturer’s standard protocols.

### Bioinformatic data analysis

Raw RNA-seq data files in FASTQ format provided by the commissioned company were aligned against the human genome GRCh38 with the HISAT2 software ^40^. The parameters for the HISAT2 calls were adapted from the ones published in the study by Baruzzo et al. ^41^ and set up to align paired-end samples:

hisat2 -p 7 -N 1 -L 20 -i S,1,0.5 -D 25 -R 5 --mp 1,0 --sp 3,0 -x /home/ww/hisatindex/grch38_r109 -1 $1 -2 $2 -S $x.sam 2>&1 | tee $x.hisat.log

The resulting files were processed with the SAMtools software ^42^ for generation of sorted binary BAM files and condensed to counts per gene via the function featurecounts from the software package subread 1.6.1 ^43^ using annotations from ENSEMBL (Homo_sapiens.GRCh38.109.gtf) ^44^. The condensed counts were read into the R/Bioconductor environment ^45^ and normalized via the limma-voom normalization ^46, 47^ after filtering for genes expressed in at least one sample with more than one CPM (counts per million). Venn diagrams were drawn via the R package Venn Diagram ^48^ using genes expressed with more than one read. For the genes from the intersection of the Venn diagrams differentially expressed genes were calculated with p < 0.05 (limma package) and a ratio of 0.6667 for down-regulation and a ratio of 1.5 for up-regulation. For the gene expression heatmaps the function heatmap.2 from the gplots package ^49^ was used with color scaling per row Z-score and Pearson correlation as similarity measure. Over-representation analysis was performed for up- and down-regulated genes and subsets of the venn diagrams assessing KEGG (Kyoto Encyclopedia of Genes and Genomes) pathways ^50^, retrieved from KEGG in October 2025, via the R-built-in hypergeometric test and Gene Ontology (GO) terms via the Bioconductor package GOstats ^51^ . For the 60 most significant (n ≤ 60, p < 0.05) resulting GO terms or pathways dot plots showing significance and number of involved genes were generated via the R package ggplot2 ^52^.

### Metascape analysis

RNA-seq-derived differential expression profiles from day 60 cerebral organoids generated from UM51 and CS789 cells were evaluated following a 24-h exposure to either DMSO or 10 µM vorinostat. Differentially expressed gene lists from the respective experimental conditions were intersected using Venn diagrams to define both common and condition-specific gene sets. These gene sets were analyzed with Metascape (https://metascape.org) to identify significantly enriched biological processes and signaling pathways. Enrichment terms were retained when they included at least three genes from the input dataset and reached an adjusted *P* value < 0.05.

### SigCom LINCS analysis and compound prioritization

To identify candidate compounds capable of reversing disease-associated transcriptional alterations in cerebral organoids, RNA-seq-derived gene expression signatures from day 60 UM51 and CS789 brain organoids were interrogated using the SigCom LINCS platform. Differentially expressed genes between CS789 and UM51 organoids were used to query LINCS perturbational signatures, enabling the identification of compounds associated with either mimicking or reversing the transcriptional alterations observed in CS789 organoids. Candidate compounds were subsequently evaluated by considering their predicted connectivity, reported cellular or tissue contexts of application, biological relevance, and supporting evidence from the available literature. Compounds with potential relevance to the cellular model and disease-associated phenotype were prioritized for further investigation.

To further assess the rationale for candidate compound selection, the most strongly dysregulated genes in CS789 organoids relative to UM51 controls were examined, with particular emphasis on genes showing increased or decreased expression and genes reported to be modulated by the candidate compounds. For the selected compound, vorinostat, genes showing prominent differential expression in CS789 organoids and known or reported responsiveness to vorinostat were subsequently evaluated for functional enrichment. These gene sets were analyzed using Metascape to identify biological processes and signaling pathways that were dysregulated in CS789organoids and potentially amenable to pharmacological modulation by vorinostat. Pathways identified through this integrative analysis were used to provide a mechanistic rationale for the subsequent experimental validation of vorinostat in day 60 cerebral organoids.

### EB neuronal induction protocol: Neuronal Progenitor cells differentiation

UM51 and CS789 human induced pluripotent stem cells (hiPSCs) were maintained on Matrigel-coated culture plates (Corning) in StemMACS™ iPS-Brew XF medium (Miltenyi Biotec). At approximately 80% confluence, cultures were dissociated into single-cell suspensions by incubation with prewarmed Accutase (Life Technologies) for 3 min at 37 °C. Cells were collected by centrifugation at 190 × g for 3 min and resuspended in STEMdiff™ Neural Induction Medium (NIM) supplemented with STEMdiff™ SMADi Neural Induction Supplement (both from STEMCELL Technologies) and 10 µM Y-27632 (Sigma-Aldrich). Cells were seeded at 10,000 cells per well in 100 µL in ultra-low-attachment 96-well plates (faCellitate GmbH). Plates were centrifuged at 110 × g for 3 min and incubated at 37 °C in a humidified atmosphere containing 5% CO₂. On day 1, the medium was fully replaced with fresh NIM containing SMADi and 10 µM Y-27632. From day 2 to day 5, half of the medium was replaced daily.

On day 5, approximately 20–30 EBs were transferred to each well of a 6-well plate coated with poly-L-ornithine (PLO) and laminin. For coating, each well was incubated with 1 mL of 15 µg/mL PLO (Sigma-Aldrich, P4957) in phosphate-buffered saline (PBS) for 2 h at 37 °C. Wells were washed twice with PBS and once with DMEM/F-12 containing 15 mM HEPES. Laminin (Sigma-Aldrich, L2020) was then applied at 10 µg/mL in DMEM/F-12 containing 15 mM HEPES, and the plates were incubated for 2 h at room temperature before EB transfer. From day 6 to day 11, attached EBs were maintained in NIM supplemented with SMADi, with daily medium changes alternating between full and half-volume replacement.

On day 12, neural rosettes were isolated using STEMdiff™ Neural Rosette Selection Reagent (STEMCELL Technologies). Cultures were washed with 1 mL of DMEM/F-12 per well and incubated with 1 mL of selection reagent per well for 1.5 h at 37 °C and 5% CO₂. The reagent was aspirated, and rosettes were detached by gently directing a stream of DMEM/F-12 towards each cluster with a pipette. The suspension was collected and centrifuged at 350 × g for 5 min. The pellet was gently resuspended in NIM supplemented with SMADi, and the rosettes were seeded in PLO- and laminin-coated 6-well plates. From day 12 to day 17, cultures were maintained in NIM supplemented with SMADi, alternating between full and half-volume medium changes each day.

On day 17, neural progenitor cells (NPCs) were dissociated into single-cell suspensions by incubation with prewarmed Accutase for 5 min at 37 °C. Cells were collected by centrifugation at 200 × g for 3 min, gently resuspended in STEMdiff™ Neural Progenitor Medium (STEMCELL Technologies), and maintained in this medium with daily changes alternating between full and half-volume replacement.

### Brain organoid differentiation protocol

UM51 and CS789 human induced pluripotent stem cells (hiPSCs) were maintained on Matrigel-coated culture plates (Corning) in StemMACS™ iPS-Brew XF medium (Miltenyi Biotec). At approximately 80% confluence, cultures were dissociated into single-cell suspensions by incubation with prewarmed Accutase (Life Technologies) for 3 min at 37 °C. Cells were collected by centrifugation at 190 × g for 3 min and resuspended in StemMACS™ iPS-Brew XF medium containing 10 µM Y-27632 and seeded at 20,000 cells per well in 100 µL in ultra-low-attachment 96-well plates. Plates were centrifuged at 110 × g for 3 min and incubated at 37 °C and 5% CO₂. On day 1, half medium was replaced with NIM supplemented with SMADi and 10 µM Y-27632. From day 2 to day 5, half of the NIM medium was replaced daily.

On day 5, approximately 20–30 EBs were transferred to a 60-mm Petri dish pretreated with Anti-Adherence Rinsing Solution (STEMCELL Technologies). EBs were maintained in NIM supplemented with SMADi until the medium switch on day 7, with daily changes alternating between full and half-volume replacement. On day 7, the medium was replaced with STEMdiff™ Neural Progenitor Medium supplemented with STEMdiff™ Neural Progenitor Supplement A (50× stock) and Supplement B (1000× stock). Cultures were maintained in this medium through day 25, alternating between full and half-volume medium changes each day.

On day 26, cultures were transitioned to neuronal differentiation medium (NDM) using a 1:1 mixture of supplemented STEMdiff™ Neural Progenitor Medium and NDM. Fresh epidermal growth factor (EGF) and fibroblast growth factor (FGF) were added at 20 ng/mL each. NDM consisted of Neurobasal™ medium supplemented with 1% B-27™ Supplement, 0.5% N-2 Supplement, 1% GlutaMAX™ Supplement (all from Gibco), and 1% penicillin–streptomycin.

From day 27 to day 41, neurospheres were maintained in NDM supplemented with freshly added brain-derived neurotrophic factor (BDNF) and neurotrophin-3 (NT-3), each at 20 ng/mL. The medium was replaced every 2 days. From day 42 to day 60, organoids were maintained in NDM without added growth factors, with medium replacement every 3 days.

### Vorinostat treatment

Vorinostat (Selleck Chemicals) was dissolved in dimethyl sulfoxide (DMSO). Day-60 brain organoids and NPCs were treated with 10 µM and 1 µM vorinostat, respectively, for 24 h. For each model, vehicle controls received DMSO at the same final concentration as the corresponding vorinostat-treated cultures.

## Results

### Early neurodevelopmental alterations in CS patient-derived cells

To investigate early neuronal development in CS, we differentiated two human induced pluripotent stem cell (hiPSC) lines, the patient-derived line CS789 and an healthy control line UM51^17,26,53–55^. CS789 was derived from a patient with cerebro-oculo-facio-skeletal (COFS) syndrome and harbors a homozygous p.R683X mutation in exon 10 of *ERCC6* (Supplementary Fig. 1A)^17,26,53,55^. To compare early neuronal differentiation between the two lines, we generated neural progenitor cells (NPCs) using the workflow shown in Fig. 1A. Following five days of neuronal induction (Fig. 1A), embryoid bodies were transferred to poly-L-ornithine/laminin-coated wells. Rosettes became visible within 24 h in UM51 cultures and approximately two days later in CS789 cultures. CS789 cultures also showed less outgrowth and poorer attachment and expansion after rosette isolation and replating (Fig. 1B).

**Figure 1:**
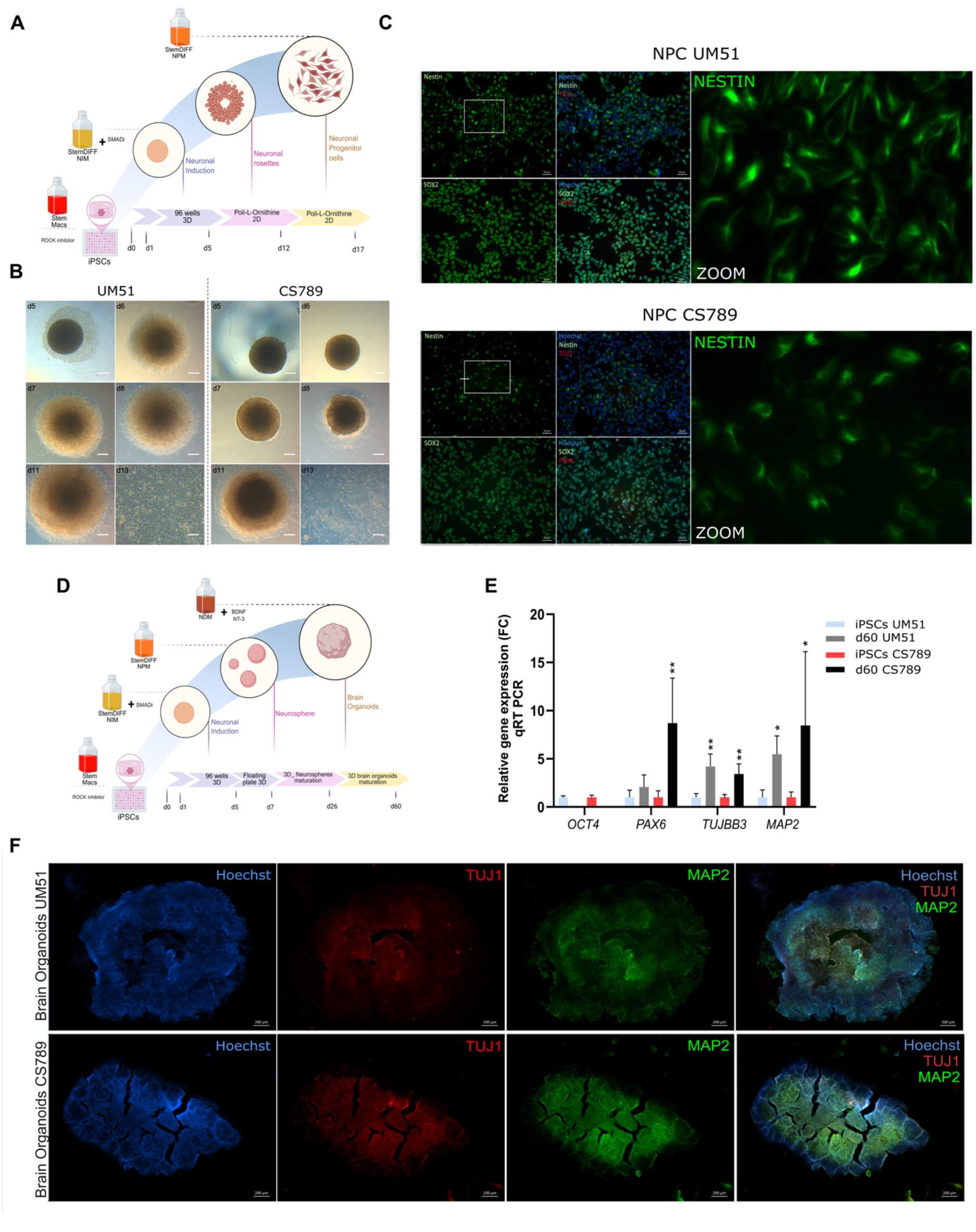
Generation and characterization of UM51 and CS789 neural progenitor cells and brain organoids. **(A)** Neural progenitor cell (NPC) differentiation workflow. Schematic created with BioRender. **(B)** Bright-field images of embryoid body attachment and neural rosette outgrowth between days 5 and 13. **(C)** NPC immunofluorescence for NESTIN (green) and Hoechst nuclear counterstain (blue). Scale bar, 50 µm. **(D)** Brain organoid differentiation workflow. Schematic created with BioRender. **(E)** Relative OCT4, PAX6, TUBB3 and MAP2 transcript levels in hiPSCs and day-60 brain organoids. Expression was normalized to RPLP0. Data are mean ± SD (n = 3). Statistical significance is indicated as follows: *p < 0.05, **p < 0.01, ***p < 0.001, and ****p < 0.0001. **(F)** Day-60 organoid immunofluorescence for TUJ1 (red), MAP2 (green) and Hoechst (blue). Scale bar, 200 µm.

NESTIN staining revealed an organized network of processes in UM51 neural progenitor cells (NPCs). However, in CS789 cultures, NESTIN expression was weaker and the filamentous processes appeared less organized (Fig. 1C). These observations may imply that differences in progenitor-associated cytoskeletal organization were already apparent at the NPC stage. Ciaffardini et al. previously reported impaired neurite extension in βIII-tubulin-positive neurons generated from human neural progenitors following CSB knockdown^56^. Nestin is also relevant to progenitor expansion, as Xue and Yuan showed that its depletion reduced mitogen-stimulated proliferation and colony formation in embryonic rat cortical NPCs^57^. In our cultures, weaker NESTIN staining accompanied limited expansion after replating, with poorer attachment potentially contributing to the expansion phenotype.

To bypass the limited expansion of adherent CS789 progenitors, we differentiated the hiPSCs in suspension, generating neurospheres and then brain organoids without isolating and replating rosettes (Fig. 1D).

Both lines generated brain organoids. At day 60, both showed lower *OCT4* expression and higher *PAX6, TUBB3* and *MAP2* expression than their respective undifferentiated hiPSCs (Fig. 1E). Immunofluorescence detected βIII-tubulin (TUJ1) and MAP2 in both lines (Fig. 1F).

### CS789 neuronal models show reduced neurospheres area and altered neuronal and cholesterol-related gene expression

Szepanowski et al. identified altered neuronal and sterol biosynthesis gene expression in CS789 organoids relative to B4 controls^17^. We examined these features using UM51 as the unaffected comparator.

*TUBB3* transcript levels were lower in CS789 NPCs, neurospheres and organoids than in the corresponding UM51 models. The level of *NESTIN* expression was significantly lower in CS789 NPCs and organoids, while *MAP2* transcript levels did not differ significantly at any stage (Fig. 2A). CS789 neurospheres had a smaller projected area at days 13 and 14 (Fig. 2B), consistent with the limited expansion observed in CS789 adherent NPC cultures (Fig. 1B).

**Figure 2:**
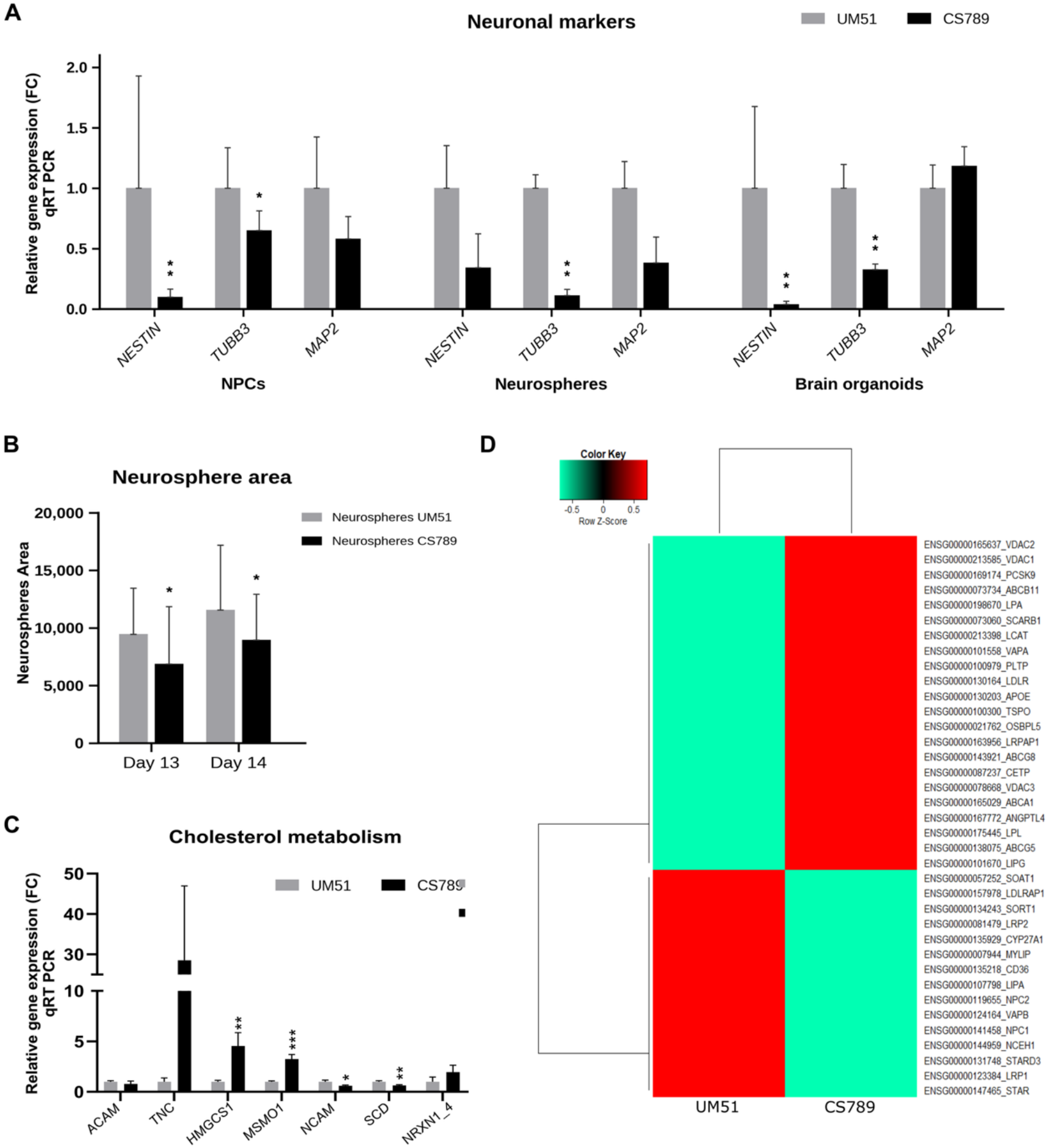
Neuronal lineage markers, neurosphere area and cholesterol-related gene expression in UM51 and CS789 neuronal models. **(A)** Relative *NESTIN*, *TUBB3* and *MAP2* transcript levels in neural progenitor cells (NPCs), neurospheres and day-60 brain organoids. Expression was normalised to RPLP0. Data are presented as mean ± SD (n = 3). **(B)** Quantification of neurosphere area in UM51- and CS789-derived cultures at days 13 and 14 of differentiation. Data are presented as mean ± SD (n = 3). **(C)** Relative expression of selected neuronal and lipid metabolism genes in day-60 brain organoids. Data in A and C are mean ± SD (n = 3). **(D)** Pearson Heatmap representation of cholesterol homeostasis-related genes in UM51- and CS789-derived brain organoids. Statistical significance is indicated as follows: *p < 0.05, **p < 0.01, ***p < 0.001, and ****p < 0.0001.

Genes involved in cholesterol and lipid metabolism that showed pronounced expression changes in the RNA-sequencing dataset reported by Szepanowski et al. were selected for targeted expression analysis in CS789 and UM51 organoids^17^. Targeted expression analysis confirmed higher levels of the cholesterol biosynthesis transcripts *HMGCS1* and *MSMO1* and lower levels of the lipid desaturase transcript *SCD* and the neuronal adhesion marker labelled *NCAM* in CS789 organoids (Fig. 2C).

RNA sequencing identified additional expression differences between CS789 and UM51 organoids (Supplementary Fig. 2A–E). In the cholesterol homeostasis heatmap (Fig. 2D), several transcripts involved in lipoprotein handling, including *PCSK9, ABCA1* and *LDLR*, had higher relative expression in CS789. Transcripts involved in intracellular sterol transport and processing, including *NPC1, NPC2, STARD3, SOAT1* and *LIPA*, had lower relative expression in CS789 (Fig. 2D).

Overall, the comparison identified differences in neuronal lineage-associated gene expression, neurosphere size and the expression of genes involved in cholesterol metabolism in CS789-derived neuronal models. The combination of increased expression of selected cholesterol biosynthesis-associated genes and reduced expression of genes involved in intracellular cholesterol handling was subsequently investigated alongside the cellular distribution of unesterified cholesterol.

### Computational prioritization of vorinostat and its transcriptional effects on CS789 brain organoids

The neural and cholesterol-associated alterations identified in CS789-derived models prompted us to investigate whether a compound predicted to oppose the disease-associated transcriptional signature could modulate selected phenotypes. SigCom LINCS was used to identify perturbation signatures that oppose CS789-associated transcriptional changes (Fig. 3A) ^32^. In this analysis, genes upregulated in CS789 tend to rank lower in a predicted reverser signature and genes downregulated in CS789 tend to rank higher.

**Fig. 3:**
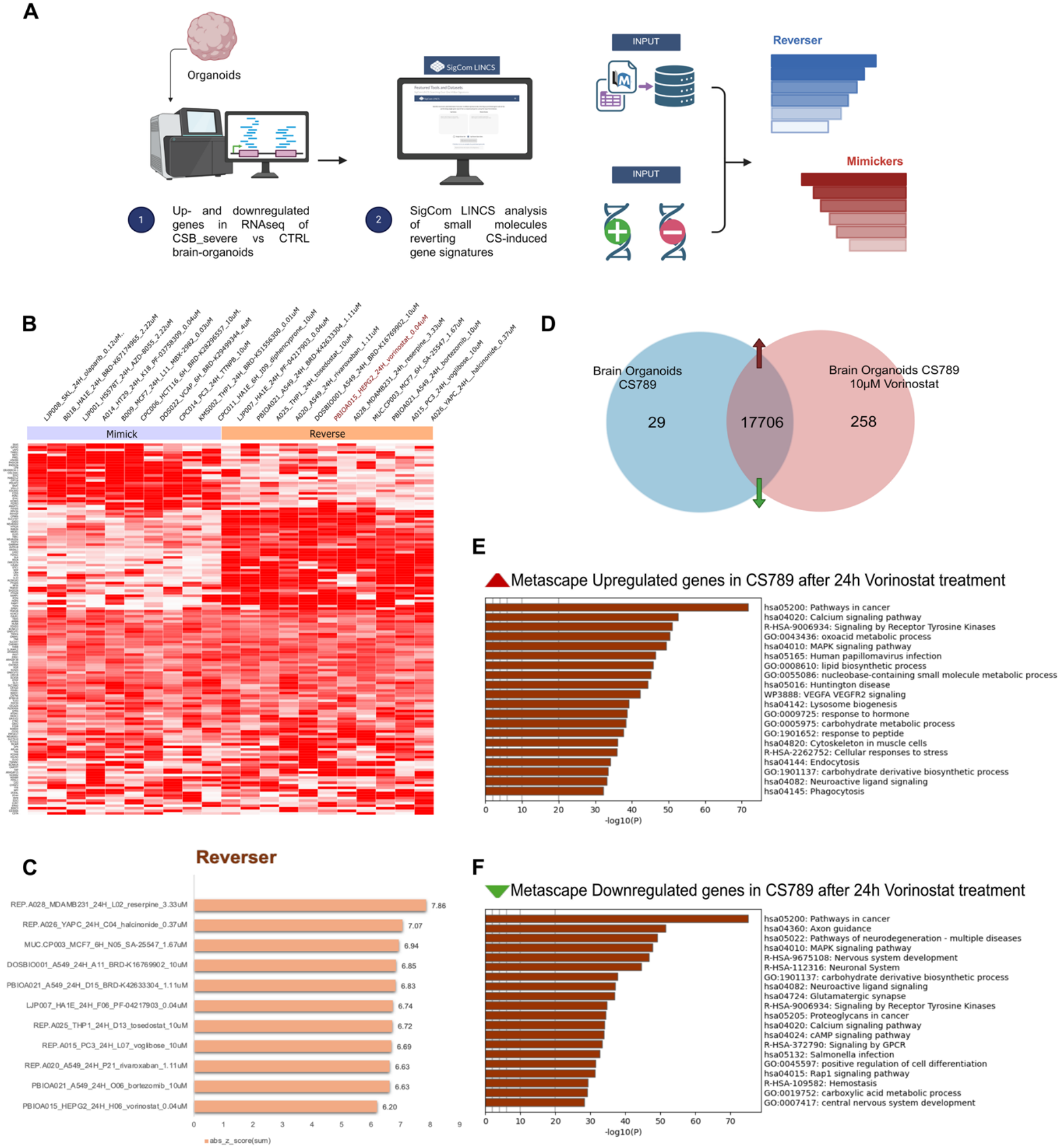
SigCom LINCS prioritisation of vorinostat and transcriptional responses in CS789 brain organoids. **(A)** Workflow of SigCom LINCS adapted from Evangelista et al.^32^. **(B)** Clustergrammer heatmap of selected predicted mimicker and reverser signatures. Rows represent genes and columns represent reference perturbation signatures. The vorinostat signature is highlighted in red in the column labels. **(C)** Selected predicted reversers ranked by absolute summed z-score. The highlighted vorinostat signature scored 6.20. **(D)** Venn diagram of genes detected in CS789 organoids with vehicle or 10 µM vorinostat for 24 h. **(E, F)** Metascape enrichment analysis of genes upregulated (E) or downregulated (F) Metascape enrichment of genes upregulated (E) and downregulated (F) after treatment. Bar lengths represent −log₁₀(P).

We first queried the platform using a gene-signature derived from our CS789–UM51 RNA-sequencing comparison (Fig. 3A and Supplementary Fig. 2A). We then repeated the analysis using the published CS789–B4 organoid dataset from Szepanowski et al. (Supplementary Fig. 3A). Both analyses used the same patient-derived CS789 line but different unaffected control lines, thus enabling us to examine whether compound prioritization was consistent across the two comparator configurations.

The histone deacetylase inhibitor vorinostat was identified as a predicted signature reverser in both comparisons (Fig. 3B–C and Supplementary Fig. 3A). Its identification in both analyses provided a rationale for selecting it for experimental evaluation in CS789 organoids. Previous reports of increased neurite outgrowth following vorinostat exposure in other experimental systems provided an additional rationale for examining its effects on neuronal associated phenotypes^58,59^.

In the published CS789–B4 dataset ^17^, we intersected dysregulated genes with those predicted to change in the opposite direction in response to vorinostat. Among overlapping genes, enrichment analysis of the 250 most highly upregulated and 250 most highly downregulated CS789 genes revealed cholesterol metabolism and lipid biosynthesis in the upregulated subset and cell morphogenesis and neuronal development in the downregulated subset (Supplementary Fig. 3B–C).

We next exposed CS789 brain organoids to vorinostat and characterized the transcriptional response by RNA sequencing. After 24 h at 10 µM vorinostat, 17,706 genes were detected in both vehicle- and vorinostat-treated CS789 organoids, 29 only with vehicle and 258 only with vorinostat (Fig. 3D). Among the treatment-upregulated genes, enriched terms included lipid biosynthesis, calcium signaling, lysosome biogenesis, endocytosis, phagocytosis and autophagy (Fig. 3E and Supplementary Figs. 4A and 5). Treatment-downregulated genes were enriched for axon guidance, glutamatergic synapse and nervous system development (Fig. 3F and Supplementary Figs. 4B and 6). The broad KEGG neurodegeneration term was enriched among both upregulated and downregulated genes (Supplementary Fig. 4A–B). Genes detected only after treatment showed enrichment for terms including cholinergic synapse (Supplementary Fig. 4C).

Lipid metabolism and neuronal pathways thus emerged from both the computational prioritization and the experimental response, providing a basis for testing individual transcripts and phenotypes in these two domains.

### Vorinostat reduces unesterified cholesterol accumulation and shifts selected cholesterol-handling transcripts in CS789 organoids

The enrichment of cholesterol-related processes in the computational analysis and the changes in lipid metabolism and lysosomal gene sets after vorinostat exposure prompted us to examine unesterified cholesterol directly in brain organoids.

Vehicle-treated CS789 organoids had significantly higher filipin III fluorescence intensities than vehicle-treated UM51 organoids (Fig. 4A–B), consistent with increased unesterified cholesterol. Vorinostat reduced the filipin III signal in CS789 organoids and increased it in UM51 organoids relative to their respective vehicle controls (Fig. 4C).

**Fig. 4:**
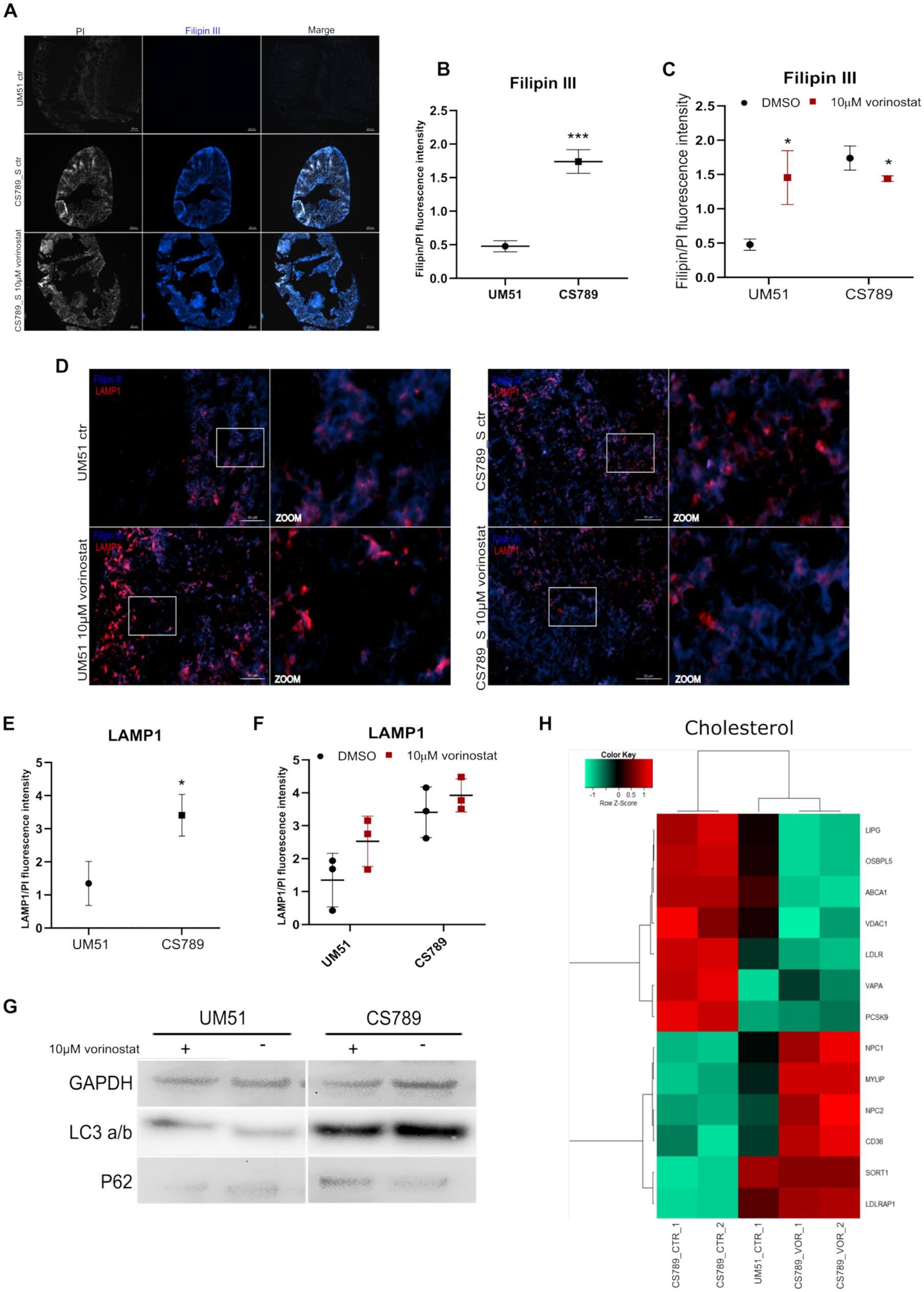
Unesterified cholesterol, LAMP1 and autophagy-associated proteins in UM51 and CS789 brain organoids. Organoids were treated with DMSO (vehicle) or 10 µM vorinostat for 24 h. **(A)** Filipin III staining of vehicle-treated UM51 (top), vehicle-treated CS789 (middle) and vorinostat-treated CS789 organoids (bottom). Propidium iodide (grey), filipin III (blue) and merged channels. Scale bars, 50 µm. **(B)** PI-normalized filipin III fluorescence in vehicle-treated UM51 and CS789 organoids (n = 3 per group). **(C)** PI-normalized filipin III fluorescence in vehicle- and vorinostat-treated organoids of both lines (n = 3 per group). **(D)** Filipin III (blue) and LAMP1 (red) co-staining in vehicle- and vorinostat-treated organoids of both lines. Boxed regions are enlarged in adjacent images. Scale bars, 50 µm. **(E)** PI-normalized LAMP1 fluorescence in vehicle-treated UM51 and CS789 organoids (n = 3 per group). **(F)** PI-normalized LAMP1 fluorescence in vehicle- and vorinostat-treated organoids of both lines (n = 3 per group). **(G)** Immunoblots of LC3A/B and p62 in UM51 and CS789 organoids treated with vorinostat (+) or vehicle (−). GAPDH served as the loading control. **Full uncropped blots Supplementary Fig.11 (H)** Hierarchically clustered heatmap of selected cholesterol metabolism genes in vehicle-treated UM51, vehicle-treated CS789 and vorinostat-treated CS789 organoids. The expanded heatmap is shown in Supplementary Fig. 7.

**Fig. 5:**
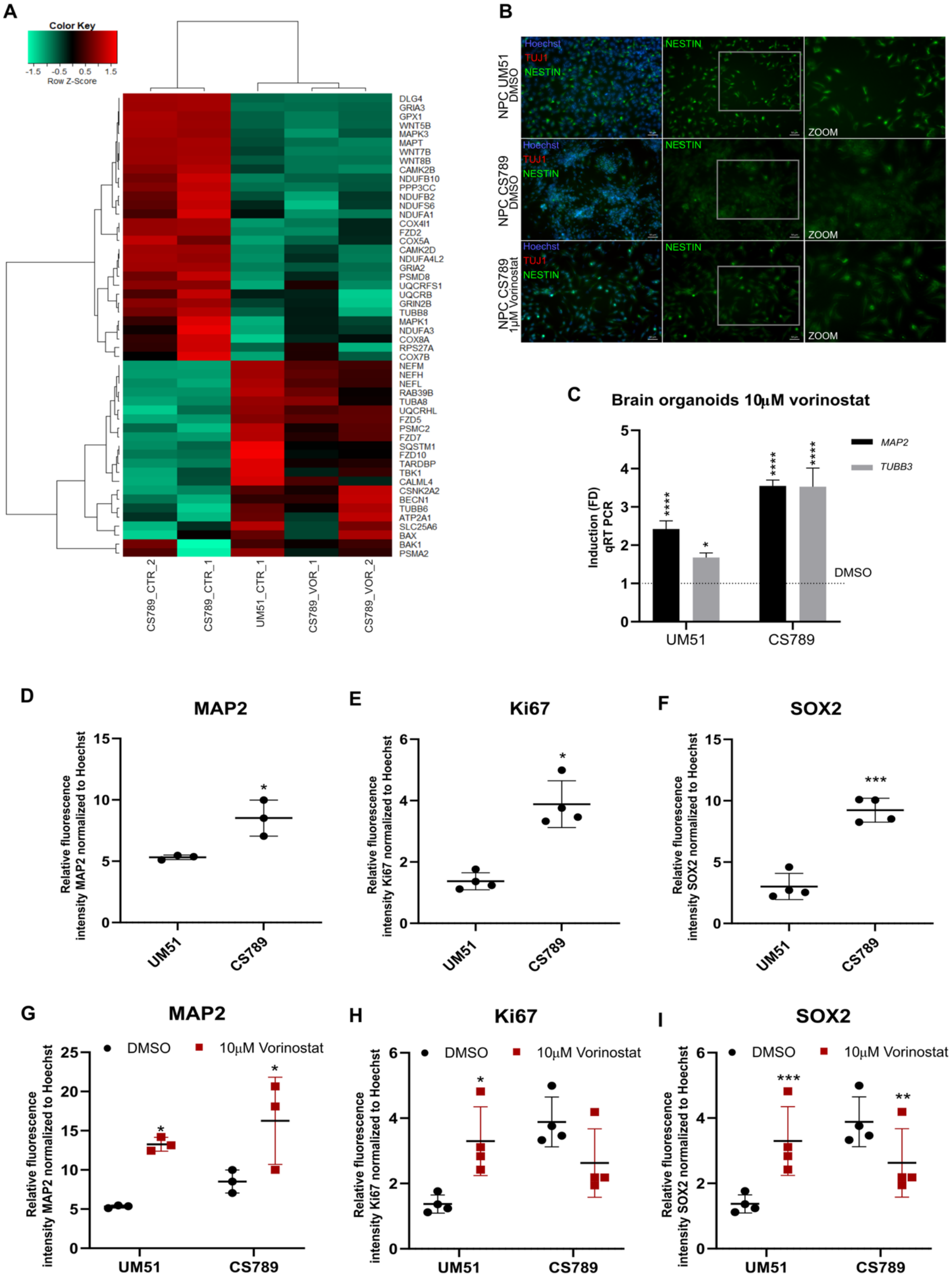
Vorinostat-associated changes in neurodegeneration-related transcripts and neuronal markers in UM51 and CS789 models. **(A)** Pearson correlation-based hierarchical clustering of selected KEGG neurodegeneration-associated genes in vehicle-treated UM51 and CS789 brain organoids and CS789 organoids treated with 10 µM vorinostat for 24 h. The full heatmap is shown in Supplementary Fig. 9. **(B)** Immunofluorescence images of vehicle-treated NPCs UM51 and NPCs CS789 treated with 1 µM vorinostat for 24 h or respective vehicle control DMSO. Images show Hoechst (blue), TUJ1 (red) and NESTIN (green). Boxed regions in the NESTIN channel are shown at higher magnification. The full set of staining images is shown in Supplementary Fig. 10A. **(C)** Relative *MAP2* and *TU*BB3 transcript abundance after 24 h with 10 µM vorinostat. Expression was normalized to *RPLP0* and the respective vehicle control was set to 1. Data are mean ± SD (n = 3). **(D–F)** Quantification of MAP2 **(D)**, Ki67 **(E)** and SOX2 **(F)** fluorescence intensity in vehicle-treated UM51 and CS789 brain organoids (N=3). **(G–I)** Quantification of MAP2 **(G)**, Ki67 **(H)** and SOX2 **(I)** fluorescence intensity in UM51 and CS789 brain organoids treated with vehicle or 10 µM vorinostat for 24 h (n=3). For panels **D–I**, marker fluorescence intensity was normalized to Hoechst fluorescence intensity. Representative images used for quantification are shown in Supplementary Fig. 10B–C. Statistical significance is indicated as follows: *p < 0.05, **p < 0.01, ***p < 0.001, and ****p < 0.0001.

Co-staining with the lysosomal membrane marker LAMP1 showed partial overlap with filipin III-positive regions in CS789 organoids, consistent with the association of accumulated cholesterol in lysosomal compartments (Fig. 4D). LAMP1 immunoreactivity was higher in vehicle-treated CS789 than in vehicle-treated UM51 organoids and did not change significantly in CS789 after vorinostat exposure (Fig. 4E–F).

To further examine the cholesterol-associated phenotype, we assessed the expression of genes involved in sterol transport and processing. Relative expression of *NPC1* and *NPC2*, which encode proteins involved in cholesterol export from lysosomes, increased after treatment. Relative expression of *ABCA1*, *OSBPL5* and *LDLR* decreased (Fig. 4H). In human neuronal stem cell-derived organoids modelling Niemann–Pick type C, Lee et al. reported cholesterol accumulation alongside alterations in autophagy and neuronal development^23^. In NPC1-deficient cellular models, Lim et al. showed that OSBP-mediated cholesterol transfer at endoplasmic reticulum–lysosome contact sites sustained aberrant mTORC1 signaling and that inhibition of OSBP restored autophagic function^24^. These studies establish a mechanistic precedent for examining both cholesterol handling and autophagy in CS789 organoids.

Vesicular trafficking and autophagy gene sets showed additional treatment-associated changes. In the lysosome panel, *LAMP1* and *CTSD* had higher relative expression and *CTSL* had lower relative expression after treatment (Supplementary Fig. 8A). In the endocytosis panel, relative expression of *RABEP1, SNX2* and *EHD4* increased, while *RAB31* and *RAB11FIP2* decreased (Supplementary Fig. 8B). In the autophagy panel, *RAB39B* and *ATG4D* increased, while *CAMKK2* and *GABARAPL1* decreased (Supplementary Fig. 8C). The phagosome panel showed higher relative expression of *M6PR* and *ATP6V0A2* and lower relative expression of *CTSL*, *RILP* and *RAB7B* (Supplementary Fig. 8D).

To investigate whether cholesterol accumulation was accompanied by alterations in autophagy-associated proteins, p62/SQSTM1 and LC3A/B were examined by immunoblotting. Both proteins showed higher abundance in CS789 organoids than in UM51 controls (Fig. 4G). The accumulation of p62/SQSTM1, an autophagy cargo receptor normally degraded during autophagic turnover, is consistent with altered autophagic clearance. Increased LC3A/B abundance may reflect changes in autophagosome formation or degradation, although these processes cannot be distinguished from static protein measurements alone.

Together, these results show reduced filipin III fluorescence in treated CS789 organoids alongside changes in transcripts associated with cholesterol handling, lysosomes, endocytosis. phagosomes and autophagy.

### Vorinostat shifts neurodegeneration-associated gene expression and neuronal marker profiles in CS789 brain organoids

Given the observed changes in cholesterol homeostasis and autophagy-associated markers following vorinostat treatment, we next investigated whether these molecular alterations were accompanied by improvements in neuronal phenotypes and neurodegeneration-associated gene expression. This was particularly relevant considering previous evidence linking intracellular cholesterol accumulation to neuronal dysfunction and impaired neurite development^25^.

In the selected KEGG neurodegeneration-associated gene set, hierarchical clustering grouped the two treated CS789 samples with the UM51 reference and placed vehicle-treated CS789 samples on a separate branch (Fig. 5A). Relative expression of glutamatergic signaling genes such as *DLG4*, *GRIA2*, *GRIA3* and *GRIN2B* and respiratory-chain genes such as *NDUFB10* and *COX4I1* decreased after treatment. Neurofilament genes (*NEFM, NEFH* and *NEFL*) and WNT receptor genes (*FZD5* and *FZD7*) showed higher relative expression.

In line with the upregulation of neurofilament-encoding genes in CS789 organoids upon treatment, adherent CS789 NPCs, NESTIN-positive processes appeared more organized after 24 h of exposure with 1 µM vorinostat (Fig. 5B and Supplementary Fig. 10A).

In vehicle-treated organoids, CS789 showed higher MAP2, Ki67 and SOX2 fluorescence than UM51, while TUJ1 fluorescence did not differ significantly (Fig. 5D–F and Supplementary Fig. 10D). Representative CS789 sections showed ventricular zone-like regions enriched in SOX2 and Ki67, with little MAP2 staining in the corresponding regions (Supplementary Fig. 10B–C).

After 24 h of treatment with 10 µM vorinostat, *MAP2* and *TUBB3* transcript levels increased in both organoid lines (Fig. 5C). MAP2 immunoreactivity also increased in both lines (Fig. 5G). SOX2 immunoreactivity decreased while Ki67 showed a non-significant decrease in CS789 (Fig. 5H–I and Supplementary Fig. 10B–C). TUJ1 immunoreactivity increased significantly in UM51, whereas the increase in CS789 did not reach significance (Supplementary Fig. 10B, E).

Vorinostat therefore shifted the expression of selected neurodegeneration-associated genes and altered neuronal marker profiles in CS789.

Together, these findings support a partial response across cholesterol-related and neuronal readouts. Whether altered cholesterol handling contributed to the neuronal response remains unresolved.

## Discussion

Cockayne syndrome (CS) is a rare multisystem disorder characterized by growth failure, neurological abnormalities and progressive neurodegeneration^1–3^. Cerebro-oculo-facio-skeletal (COFS) syndrome represents the severe prenatal end of the CS spectrum and is associated with profound abnormalities in brain development^1,2,4,6^. Although defective transcription-coupled nucleotide excision repair is a defining feature of CS, it does not fully explain the complexity of its neurological manifestations^7–9,12,13^.

Increasing evidence indicates that CSB deficiency also affects cellular processes involved in neuronal differentiation, neurite formation and synaptic function. In addition, recent transcriptomic analyses of patient-derived neuronal models have identified alterations in cholesterol biosynthesis-related gene expression, suggesting that disturbances in lipid homeostasis may contribute to the neurological phenotype^14,15,17,26^. These findings provided the rationale for examining neuronal development and cholesterol homeostasis in neural progenitor cells (NPCs) and brain organoids derived from the CS789 human induced pluripotent stem cell line.

This study integrated transcriptomic drug prioritization with experimental treatment to investigate whether a computationally predicted transcriptional signature reversal could be accompanied by measurable molecular, biochemical and cellular changes. SigCom LINCS prioritised vorinostat as a potential candidate for reversing the CS789-associated transcriptional signature in two organoid RNA-sequencing datasets, each using a different unaffected comparator. Following short-term exposure, selected cholesterol-handling and neurodegeneration-associated transcripts in CS789 organoids shifted towards the UM51 profile. These changes were accompanied by lower filipin III fluorescence in CS789 organoids and changes in neuronal marker readouts across the two models. The agreement between the predicted direction of change and these experimental responses supports partial reversal of selected features of the CS789 phenotype.

The cholesterol findings extend the biosynthesis-related transcriptional changes reported by Szepanowski et al.^17^ by showing that CS789 organoids also exhibit an elevated filipin III signal, consistent with increased unesterified cholesterol. At baseline, higher expression of selected biosynthetic genes coincided with lower expression of genes involved in intracellular cholesterol handling, suggesting that changes in both synthesis and trafficking could contribute to this phenotype. The partial overlap of filipin III and LAMP1 signals in representative sections identify late endosomal and lysosomal compartments as potential sites of cholesterol accumulation.

Niemann–Pick type C provides a precedent for the relationship between defective lysosomal cholesterol transport, sterol accumulation and disruption of autophagy and neuronal development. The reduction of cholesterol accumulation by histone deacetylase (HDAC) inhibitors in NPC1-mutant human fibroblasts also provides a precedent for the sterol response observed after vorinostat exposure^23,56^ .

In CS789 organoids, the decrease in filipin III fluorescence after vorinostat exposure was accompanied by increased relative expression of *NPC1*, *NPC2* and other transcripts involved in intracellular sterol handling. Changes in endocytosis, phagosome and autophagy gene sets further suggest that the transcriptional response extended to pathways involved in vesicular trafficking and degradation. The decrease in *ABCA1* expression could reflect altered cholesterol trafficking or a feedback response to a change in cellular sterol load. A link between ABCA1-dependent cholesterol trafficking and neuronal dysfunction has also been reported in models of Parkinson’s disease ^25^. In the present study, LAMP1 immunoreactivity remained elevated. Modest decrease in p62/SQSTM1 in CS789 brain organoids upon vorinostat treatment suggest an effect on cargo protein and possible positive readouts on autophagic flux but immunoblots cannot distinguish altered autophagosome formation from altered clearance. Direct measurements of lysosomal export and autophagic flux are needed to determine how vorinostat lowers sterol signals.

The neuronal findings imply that the CS789 phenotype varied with developmental stage and culture context. Delayed rosette outgrowth and limited expansion of adherent progenitors coexisted with SOX2- and Ki67-enriched regions in CS789 organoids. Together, these observations suggest that the phenotype involves both early progenitor outgrowth and the spatial distribution of progenitor-like cells during organoid development. Previous work by Wang et al. showed that pharmacological modulation of downstream signaling can improve neuronal differentiation in a CSB-deficient model^14^. Here, vorinostat reduced SOX2 immunoreactivity in CS789 organoids and improved the organization of NESTIN-positive intermediate filaments in CS789 NPCs. These observations suggest effects on progenitor state and cytoskeletal organization at two developmental stages.

The neuronal response likewise combined directional reversal with broader effects of vorinostat. In treated CS789 organoids, relative expression shifted towards UM51 for selected glutamatergic, respiratory-chain and neurofilament genes (NEFL, NEFM and NEFH), and SOX2 immunoreactivity decreased.

An important strength of this study is the integration of computational drug prioritization with experimental evaluation in a patient-derived neuronal model. Rather than relying exclusively on transcriptomic predictions, we assessed the response to vorinostat across gene expression, cholesterol accumulation, lysosomal and autophagy-associated proteins, and neuronal differentiation markers. The convergence of selected molecular and biochemical changes supports the use of this approach to identify compounds that may modulate disease-associated phenotypes in CS.

Nevertheless, several limitations should be considered. The study was based on a single patient-derived CS line and a non-isogenic control line, meaning that differences between the lines cannot be attributed exclusively to the disease-associated genotype. Furthermore, both RNA-sequencing datasets used for SigCom LINCS analysis were derived from the same COFS patient line, CS789, which limits the generalization of the prediction across patients. However, each dataset used a different unaffected comparator, allowing the consistency of the prediction to be assessed across two control reference backgrounds. Vorinostat was prioritized in both comparisons, supporting the reproducibility of the prediction within the CS789 model. Validation in additional patient-derived lines is needed to determine whether the prediction extends to other individuals with COFS, although the rarity of the condition and the limited availability of patient-derived lines make such validation challenging. Finally, the short treatment period also means that the present study primarily captures an early response to vorinostat. Dose- and time-course studies, including later assessment points, could establish whether these early changes are followed by more pronounced alterations in lysosomal and autophagy-associated readouts.

In conclusion, transcriptomic drug prioritization identified vorinostat as a candidate that partially reversed selected components of the CS789-associated transcriptional signature in vitro. The shift towards the unaffected comparator was accompanied by reduced filipin III fluorescence in CS789 brain organoids and changes in neuronal differentiation markers and progenitor cytoskeletal organization. These findings support the use of patient-derived neuronal models to test compounds predicted to reverse disease-associated transcriptional signatures and identify cholesterol handling and neuronal cell state as priorities for follow-up in CS and COFS.

## Acknowledgments

The authors are grateful to the medical faculty of Heinrich Heine University and the Deutsche Forschungsgemeinschaft (DFG-German Research Foundation) - 417677437/GRK2578 for the financial support.

## Authors Contribution

A.L.: Conceptualization, Methodology, Investigation, Formal analysis, Data curation, Visualization, Writing and editing. W.W.: Bioinformatics analysis, Data curation, Visualization. J.A.: Conceptualization, Supervision, acquisition of funding and editing. All authors read and approved the submitted version of the manuscript.

## Ethics approval and consent to participate

The use of iPSCs for this study was approved by the Ethical Committee of the medical faculty of Heinrich Heine University, Düsseldorf, Germany. (protocol code: 5704). All samples were collected with the informed consent of the donor.

## Consent for publication

Not applicable. This manuscript does not contain any individual person’s identifiable data, images, or other information requiring consent for publication.

## Availability of data and materials

